# Microgel network structure, stiffness, and interparticle interactions shape multiscale rheological properties of granular hydrogels

**DOI:** 10.64898/2026.12.15.774267

**Authors:** V. Rivera-Llabres, J. Lee, J. Brownridge, S.A. Rogers, B.A.C. Harley

## Abstract

Granular hydrogels are an exciting class of materials that can be injected, form porous structures, and are highly modular in their assembly. Their multi-scale properties are dependent on both yield stress and shear-thinning behaviors. Rheological performance has been correlated with the size, shape, and packing of microgels, the fundamental unit of granular assemblies, but the role of the polymer network architecture remains poorly understood. Current analytical methods rely on oversimplified approaches that treat granular hydrogels as purely elastic below, or fully viscous above, a yield point. Here, we create a library of polyethylene glycol (PEG) microgels across a range of molecular network architectures, varying polymer w/v% and intercrosslink distance. We then employ the Kamani-Donley-Rodgers rheological model that unifies the viscoelastic properties of yield stress materials to connect macroscale rheological behavior with molecular parameters of the hydrogel network. We use large amplitude oscillatory shear tests to observe granular material behavior across elastic, yielding, and flow regimes. Both the polymer w/v% and the intercrosslink distance shape macroscale rheology. Polymer w/v% increases structural viscosity, yield stress, storage modulus, and Brittility, a measure of local vs. global moduli. Intercrosslink distance reduced all parameters but Brittility. Brittility was most strongly influenced by microgel packing. Interparticle interactions, introduced via guest-host interactions between microgels, did not change macroscale rheological behavior but drove a modest increase in structural viscosity. These results confirm polymer network architecture can be used to tune the macroscale rheological properties of granular hydrogels independent of conventional design parameters (packing, microgel size).

## 1 Introduction

Granular hydrogels are an emergent class of modular materials formed of individual hydrogel microparticles also referred to as microgels. These microgels are packed or jammed together to form macrostructures at the millimeter scale.(*1*) Individual microgels are formed by multiple methods, most commonly batch emulsions,(*2, 3*) electrospraying,(*4–6*) and microfluidic emulsions(*7, 8*) to form spherical microgels or mechanical fragmentation of bulk hydrogels to form irregular microfragments.(*9, 10*) Granular assemblies can be made of mixtures of microgels with differing chemistry, mechanics, and size to build heterogeneous biomaterials.(*7, 11*) The packing of these microgels into macrostructures give them a unique set of properties over bulk hydrogels like their injectability, and interstitial porosity.(*12*) Both injectability and interstitial porosity depend on the extent of packing and packing of these microgels highly depend on their size, stiffness, and shape.(*13, 14*) Interparticle interactions shape shear-thinning behavior of microgel assemblies, displaying fluid-like or injectable phenomena at large strains and high strain rates, while recovering a solid like structure after the removal of applied stress or strain.(*1*) Their shear-thinning behavior motivates their use as injectable materials or inks for 3D printing applications.(*15, 16*) Further, the packing of discrete microgels leads to an interconnected porosity with advantages in regards to diffusion(*8*) as well as vasculogenic potential(*17*) and cell migration,(*18*) or infiltration(*14*) in tissue engineering applications.

Owing to their shear-thinning behavior, the mechanical behavior of granular hydrogels is most commonly understood via rheological analyses.(*19*) Traditionally, rheological analyses of yield stress fluids has been theoretically approached as materials with two distinct behavioral regimes split by the yield stress. This approach invokes the Olroyd-Prager formalism in which materials undergoing deformations below the yield stress are thought of as elastic solids, while above the yield stress their behavior is fully viscous or fluid as a Bingham fluid.(*20*) This approach conceptualizes yielding as a discontinuous process with an instantaneous transition between elastic and viscous behavior with the yield stress approached in a quasi-static manner.(*20*) While this conceptualization of an instant yielding transition has largely failed to agree with the observed transient response,(*21–23*) this formalism has remained as a foundation of modern rheology and the lens through which granular hydrogels have been considered.(*24*)

Recovery Rheology approaches consider strain as a composite parameter that can be decomposed into recoverable and unrecoverable components, recently formalized via the construction of the Kamani-Donley-Rodgers (KDR) model which accurately accounts for the transient nature of yielding via a rate-dependent relaxation time.(*25*) This model conceptualizes yielding as gradual transition region, in which the rate at which recoverable strain is accumulated also affects the unrecoverable or plastic deformation and asserts that plastic deformation can occur transiently below the yield stress. It also provides descriptors for different yielding behaviors of yield stress fluids, notably ductile vs. brittle yielding can be described by a “brittility” factor.(*26*) Brittility (Bt) modifies the rate at which recoverable strain accumulation affects the acquisition of unrecoverable strain. Prior work in our lab, in collaboration with the Rogers lab, has demonstrated that yielding of granular hydrogels comprised of mixtures of discrete microgels can be described by the KDR model and a brittility factor.(*7*) It established that the KDR model can capture yielding behavior of granular hydrogels based on commonly studied parameters like polymer w/v%, and microgel diameter. However, the effect of the underlying polymer network structure that defines each microgel was not rigorously assessed. The rise of new approach methodology frameworks recently has motivated efforts to create cell-laden microgels then assemble them into granular engineered tissue models for studies of disease progression and therapy. As tissues are highly heterogeneous in mechanics and chemical composition, the modularity afforded by granular hydrogels to control the local microenvironment of cells inside microgels is particularly valuable. Hence, understanding the role of the underling polymer network structure is a key parameter for the design of next-generation granular tissue models. The KDR model offers the potential to develop structure-function-property relationships connecting microgel network properties with the rheological performance of granular assemblies.

Here we performed large amplitude oscillatory shear tests on granular assemblies formed from a library of polyethylene glycol (PEG) based microgels. We formulated PEG microgels using 4-arm PEG-Maleimide (4PMAL) crosslinked with a range of linear or 4-arm thiolated molecules to define the rheological consequence of polymer w/v%, crosslinker structure (linear vs 4-arm), and crosslinker size (molecular weights). We collected transient data during linear and non-linear behavior then used the KDR model with brittility to identify continuum level model parameters that describe molecular parameters of individual microgels. We report the effect of overall polymer wt% and intercrosslink distance on linear and non-linear rheological performance of granular PEG hydrogels via KDR model parameters: brittility, structural viscosity, yield stress, and elastic modulus. We report on the effect of increased packing density on model parameters. Lastly, we characterized the effect of increased inter-particle sticking on the model parameters using microgels containing guest-host inclusion complexes. We define the ability of the KDR model to accurately describe complex rheological behavior of jammed assemblies of microgels for a range of engineering applications.

## 2 Materials and Methods

### 2.1 Materials

20 kDa 4-arm PEG Maleimide (4PMal, A7029), 5 and 10 kDa 4-arm PEG Thiol (PTT, A7002 and A7008), and 3.5kDa PEG dithiol (PDT, A4001) were procured from Jenkem Technologies. Dithiothreitol (DTT), Sorbitan Monoleate (Span-80, S6760), 1-Adamantanethiol (659452) and mineral oil light (M5909) were obtained from Sigma Aldrich. 1 kDa FITC-PEG-Thiol (FL044003-1K) was purchased from BiopharmaPEG. Triton X-100 (Electrophoresis) (BP151-500) was obtained from Fisher BioReagents. Gibco 1X phosphate buffer saline (10010023) was obtained from ThermoFisher. Cylindrical silicon molds (664201) were procured from Grace Biolabs.

### 2.2 Equipment and software

Vortex Genie 2 mixer (50-728-002) from Fischer Scientific. Modular Compact Rheometer (MCR) 302 from Anton Paar. Durapore® 0.22 µm PVDF membrane filters (GVWP04700) were acquired from Millipore Sigma. An Instron 5943 from Instron was used for compression tests of macrogels. Leica DMi8 (Leica Microsystems, Inc., Deerfield, IL) and Zeiss LSM 880 (Carl Zeiss Confocal Microscopy, Oberkochen, Baden-Württemberg, Germany) confocal microscopes were used for imaging fluorescent microgels and packed microgels, respectively. Imaris 10.1.1 (Oxford Instruments) was used for analyzing 3D confocal images.

### 2.3 Microgel formation via batch emulsions

Microgels were formed using a batch emulsion process (**Figure S1**). A continuous phase composed of light mineral oil and 3% SPAN-80 was mixed and stored until use. The droplet phase was composed of 4PMal as the main polymer and either PTT, DTT or PDT as crosslinker. The 4PMal and crosslinker solution were prepared separately at a reduced pH (5.0 - 5.4) to reduce the Mal to thiol reaction speed and allow for mixing of both solutions. After both solutions were quickly mixed via pipetting up and down, the mixture was added to the previously prepared continuous phase at a 20X oil:droplet phase ratio and vortexed for 30 s at a level of 10 to form PEG droplets. The emulsified mixture was then placed in a shaker at 60 RPM for 30 min to allow droplets to crosslink into a microgel. Upon crosslink, the mixture was centrifuged at 3K RCF for 5 min and the supernatant oil removed. A 0.3% Triton X-100 in 1X PBS solution was added to the pellet, mixed via pipetting, and then vortexed to break apart the pellet. The microgel solution was re-centrifuged and the supernatant removed. This wash was repeated 3 times with the triton solution then twice with 1X PBS.

### 2.4 Macrogel formulation for compression testing

Macrogels formulated for compression testing were made by mixing a 4PMAL stock with a PTT, DTT or PDT crosslinker solution. 4PMAL and crosslinker solutions were prepared at a pH of 5.0-5.4 to slow down the reaction and allow for mixing of the components and pipetting to a cylindrical mold of dimensions 1.8 mm height and 9 mm diameter (**Figure S2**). After injection into mold, the hydrogel was allowed to crosslink for 30 min and then placed in neutral 1X PBS overnight while stirring in a shaker plate at 60 RPM until test.

Compressive Young’s moduli of hydrogels were obtained from the stress–strain curve in unconfined compression at 25 °C using an Instron 5943 (Instron, Norwood, MA) as previously described.(*27*) In brief, samples for mechanical testing were compressed at a rate of 0.1 mm/min and the moduli were calculated using a custom MATLAB code (Mathworks, Inc., Natick, MA). Raw compression data was smoothed with a moving average (n = 3) and contact with the hydrogel surface was established by 10 consecutive load outputs above 0.005 N. The moduli were calculated from a fit to the linear regime of 15% strain, with an initial offset of 2.5% strain.

### 2.5 Granular hydrogel formation

Granular hydrogels were formed as shown in **Figure S3** by taking washed microgels and centrifuging at either 300 (low) or 3000 (moderate) RCF x 5 min to achieve an initial low and moderate packing and the supernatant was removed. Then, microgel pellets were transferred with a positive displacement pipet to a 15 mL conical tube with a filter membrane formed into a cone and placed on top. Microgels were then filtered at 300 RCF x 5 min to achieve the highest packing by removing interstitial water. For rheometric assessment, filtered microgels were then scooped with a spatula and transferred to a rheometer plate.

### 2.6 Rheological assessment

All hydrogels were tested within three hours of microgel formation and packing. The rheology of granular hydrogels was tested on an MCR 302 Anton Parr rheometer using a 20 mm parallel plate geometry. Packed granular hydrogels were scooped from the filters onto the rheometer plate using a spatula. Oscillatory shear tests, including frequency and amplitude sweeps, were performed for all samples. Linear viscoelastic behaviors were determined by sweeping the frequency from 1 to 10 rad/s at a small amplitude of 0.1%. These were repeated between each amplitude sweep to ensure reproducibility. The consistent results of the frequency sweep confirm that the rheological properties remained unchanged throughout the test. Amplitude sweeps were carried out at 1 rad/s, with amplitudes ranging from 0.1% to 1000%.

Rheological data from amplitude sweeps were studied under three established regimes. Linear (small deformation), transitional (intermediate deformations), and non-linear (largest deformation) regimes. First, the natural log of the storage and strain was obtained and the slope calculated at each point. The small to intermediate deformation transition was defined at the largest deformation where the materials displayed a linear response to strain (until G”/G’ remained constant). The intermediate to large deformation transition was defined from the slope of G’, with the transition defined by the point where slope reached a constant value. Constant values were established by taking the average of the slope and the standard deviation and the cut off set at the initial deformation that was within the standard deviation of the average slope and was followed by three straight values within the standard deviation.

### 2.7 Kamani-Donley-Rogers model with brittility and parameter determination

The KDR model describes the rheology of yield stress fluids above and below the yield stress in a single continuous model.(*25*) The 1-D version of the model is

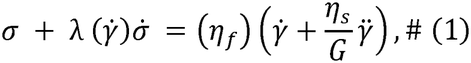

where σ and σ̇ are the shear stress and its temporal derivative, γ̇ and γ̈ are the strain rate and its acceleration, η_f_ is the flow viscosity, η_s_ is the structural viscosity, G is the elastic modulus, and λ (γ̇) is the rate-dependent relaxation time.

The rate-dependent relaxation time combines the recoverable and unrecoverable components

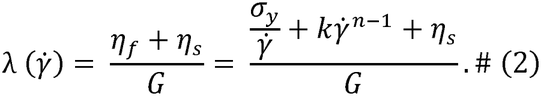

In the KDR model, the flow viscosity is dependent on the total strain rate, which includes the rate at which recoverable deformation is acquired as well as the unrecoverable strain rate. Thus,

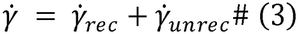

To account for the brittle and ductile yielding, the KDR model has been modified via a factor called brittility, Bt.(*26*) In this formulation, the effective shear rate is,

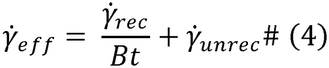

With the application of the effective shear rate the relaxation time in eq (2) becomes,

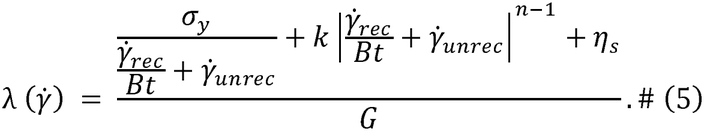

This brittility factor affects the recoverable strain rate of a material and thereby how recoverable strains assist plastic deformation or flow.

The KDR model has 6 parameters that need to be determined: the elastic modulus, G; the structural viscosity, η_s_; the yield stress, σ_y_; the consistency index, k; the flow index, n; and the brittility, Bt. The G and η_s_ are obtained from the linear viscoelastic regime, where G = G’(*ω*) and η_s_ = G’(*ω*)/*ω*. These can be obtained from the frequency sweep performed at small strain amplitudes. σ_y_, k, n, which describe the flow viscosity follows the form of the Herschel-Bulkley model. Brittility (Bt) can be obtained by fitting the transient behavior at the large strain amplitudes of an amplitude sweep. We performed oscillatory shear tests from linear to non-linear regime to understand the behavior of granular hydrogels and used the KDR model with brittility to leverage model parameters as descriptors of molecular parameters of individual microgels via assessment of continuum level rheology to develop structure-property relationships.

### 2.8 Fluorescent imaging and image analysis

Fluorescent microgels for sizing were imaged in a DMi8 Yokogawa spinning disk confocal microscope equipped with a Hamamatsu EM-CCD digital camera and a 20X objective. Images were then imported into Image J for analysis.(*28*) Images were made binary and filtered for circularity by taking 4π times the division result of the area by the perimeter squared as is set in the “analyze particles” tool, with values ranging from 0.0 to 1.0, with 1.0 being a perfectly circular object. Areas were obtained from circular objects, and effective diameters were calculated from obtained areas.

Packed fluorescent microgel images were acquired at 20× magnification in a Zeiss LSM 880 confocal microscope with ∼20-40 µm z-stacks at a 0.89 µm step size. Imaris 10.1.1 software (from Oxford Instruments, Santa Barbara, CA) was used to analyze imported Z-stacks of packed microgels from CZI files. CZI files were converted into imaris native files. Surfaces were created around all microgels based on absolute contrast between microgel and background. The total volume enclose by the microgel surfaces was subtracted from the total z-stack volume to determine the empty volume or porosity was reported as a percentage of the total volume.

### 2.9 Statistics

Microgel diameters were reported as geometric mean, geometric standard deviation, and geometric variance from fitted lognormal distributions. Stiffness and volumetric swelling are reported as the mean and standard deviation. Two-way ANOVA with an uncorrected Fisher’s LSD post hoc analysis were reported to compare stiffness and volumetric swelling across groups. All plots and statistics were generated in GraphPad Prims 10.

## 3 Results

### 3.1 Formulation and characterization of microgel populations

We evaluated the effect of polymer w/v% and average intercrosslink distance using microgels composed of 4PMAL and various crosslinkers (5k PTT, 10k PTT, DTT, or 3.5k PDT). Microgels were created via batch emulsion under identical conditions (30s stirring time; 30min crosslinking time) and with a constant 1:0.5 maleimide:thiol ratio (**Table 1**). As expected, batch emulsion microgels displayed dispersity (**Figure 1A**). Changes in polymer w/v% and average intercrosslink distance led to slight changes in microgel average diameter. However, all microgel groups possessed average diameters between 9-21 µm (**Figure 1B**).

**Figure 1.**
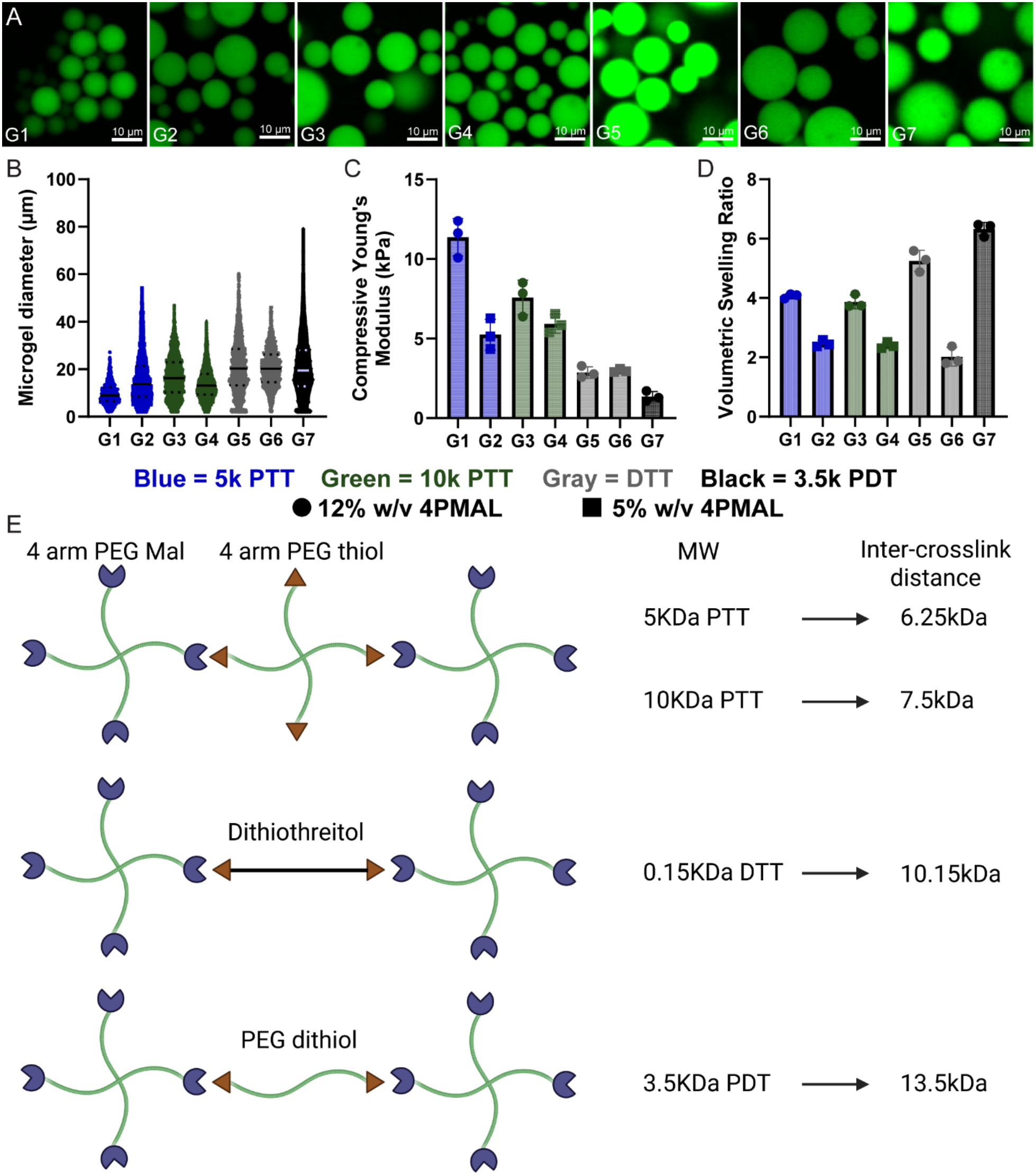
Formation of PEG-Mal microgels via batch emulsions. (A) Fluorescent microscopy images of microgels in each network. (B) Microgel diameter distributions for each network condition. (C) Compressive Young’s Modulus of bulk hydrogels of each network condition (n=3). (D) Volumetric swelling ratio of bulk hydrogels of each network condition (n=3). (E) Schematic representation of the molecular networks for each condition. Batch emulsion conditions for mixing, ratio between oil to droplet phase, and reaction ratio were kept the same. Average crosslink distance varies by changing crosslinker molecular weight and functionality.

**Table 1.** Descriptive parameters of all microgel groups formulated via batch emulsions.

| Group | 4-PMAL (mg/mL) | Crosslinker ID (kDa) | Crosslinker functionality | Average distance between crosslinks (kDa) | Geometric mean diameter (µm) | Compressive Young’s modulus (kPa) |
|---|---|---|---|---|---|---|
| 1 | 120 | PTT (5) | 4-arm | 6.25 | 9.47 ± 1.65 | 11.37 ± 1.18 |
| 2 | 50 | PTT (5) | 4-arm | 6.25 | 18.47 ± 2.05 | 5.25 ± 0.98 |
| 3 | 120 | PTT (10) | 4-arm | 7.5 | 14.34 ± 2.08 | 7.58 ± 1.08 |
| 4 | 50 | PTT (10) | 4-arm | 7.5 | 13.39 ± 2.34 | 5.92 ± 0.58 |
| 5 | 120 | DTT (0.15) | Linear | 10.15 | 13.95 ± 1.95 | 2.87 ± 0.36 |
| 6 | 50 | DTT (0.15) | Linear | 10.15 | 13.63 ± 1.70 | 2.98 ± 0.10 |
| 7 | 120 | PDT (3.5) | Linear | 13.5 | 21.83 ± 1.89 | 1.36 ± 0.32 |

Macrogel versions of all microgel groups were made and analyzed via compression testing to evaluate the effect of our two main molecular parameters (polymer w/v% and average crosslink distance) on the mechanical properties of bulk hydrogels. While differences may occur between bulk and microgel mechanics, those differences were negligible in hyaluronic acid hydrogels.(*29, 30*) Compression analysis showed bulk hydrogel Young’s modulus decreases with increasing intercrosslink distance (**Figure 1C**). Further, polymer w/v% has a less pronounced effect on the compressive Young’s modulus versus crosslinker functionality (**Figure S4A),** with the crosslinker accounting for 52% of the observed differences. We did not formulate a bulk hydrogel for the 5% w/v with a 3.5K PDT crosslinker condition, so 2-way ANOVA comparisons were performed for groups 1-6 only. **Table 1** summarizes the average compressive Young’s modulus determined for each group.

Macrogel swelling was calculated from bulk hydrogel measurements, comparing the initial hydrogel volume (that of the mold) with the volume of the hydrated gel (**Figure 1D**). While hydrogel swelling is dependent on both polymer w/v% and crosslinker, polymer w/v% accounted for 82% of the total variation as assessed via 2-way ANOVA and post hoc analysis (**Figure S4B**).

### 3.2 Reduction in polymer % leads to a reduction in all KDR model parameters

We subsequently performed rheological analyses of the formulated microgel groups to define the effect of polymer w/v% and average intercrosslink distance on the yield stress behavior of microgel assemblies. Model parameters (*G*, elastic modulus; η_*s*_, structural viscosity; σ_*y*_, yield stress; *Bt*, brittility) were determined from experimental data from granular assemblies created via sequential centrifugation using an initial pre-filtered centrifugation step at 300 RCF or 3000 RCF. The higher initial centrifugation speed (3000 RCF) was performed to effectively pack the softer microgels, shown as groups 5 and 7 in **Table 1**. 5% w/v 4PMAL microgels with a DTT crosslinker (Group 6) were not evaluated due to poor recovery after fabrication. This was followed by filtered centrifugation carried at the same speed (300 RCF) for all groups (**Table 2**). Groups I-IV provide insight primarily about the role of polymer concentration, while Groups V-VII provide insight about the role of average intercrosslink distance on the rheological properties of granular hydrogels. To enable comparison between groups, Group I microgels were also packed using the higher pre-centrifugation step (Group V).

**Table 2.** Granular hydrogel forming conditions and rheological groups studied.

| Rheology groups | Pre-filtered centrifugal speed (RCF) | Filtered centrifugation speed (RCF) | Crosslinker ID (kDa) | 4-PMAL (mg/mL) | Average distance between crosslinks (kDa) |
|---|---|---|---|---|---|
| I | 300 | 300 | PTT (5 kDa) | 120 | 6.25 |
| II |  | 300 |  | 50 | 6.25 |
| III |  | 300 | PTT (10 kDa) | 120 | 7.5 |
| IV |  | 300 |  | 50 | 7.5 |
| V | 3000 | 300 | PTT (5 kDa) | 120 | 6.25 |
| VI |  | 300 | DTT (.15 kDa) | 120 | 10.15 |
| VII |  | 300 | PDT (3.5 kDa) | 120 | 13.5 |

Amplitude sweeps of groups I-IV showcase the effects of polymer w/v% and average intercrosslink distance on the linear (small deformation), transitional (intermediate deformation), and non-linear (large deformation) behavior of granular hydrogels (**Figure 2**). For both 5K and 10K PTT crosslinkers as the polymer w/v% decreases, the magnitude of the recoverable properties; elastic modulus, and structural viscosity also decreases (**Table 3** and **Figure 2B, red slope**). Notably, granular Brittility was not influenced by crosslinker molecular weight, but does change with polymer w/v%. The effects of crosslinker molecular weight are more clearly observed across the higher polymer w/v% (groups I vs III). Here, the elastic modulus, structural viscosity, and the yield stress doubled in magnitude when the molecular weight of the crosslinker was doubled (5K vs 10K PTT). However, for lower polymer w/v% (groups II vs IV) the intercrosslink distance did not influence model parameters.

**Figure 2.**
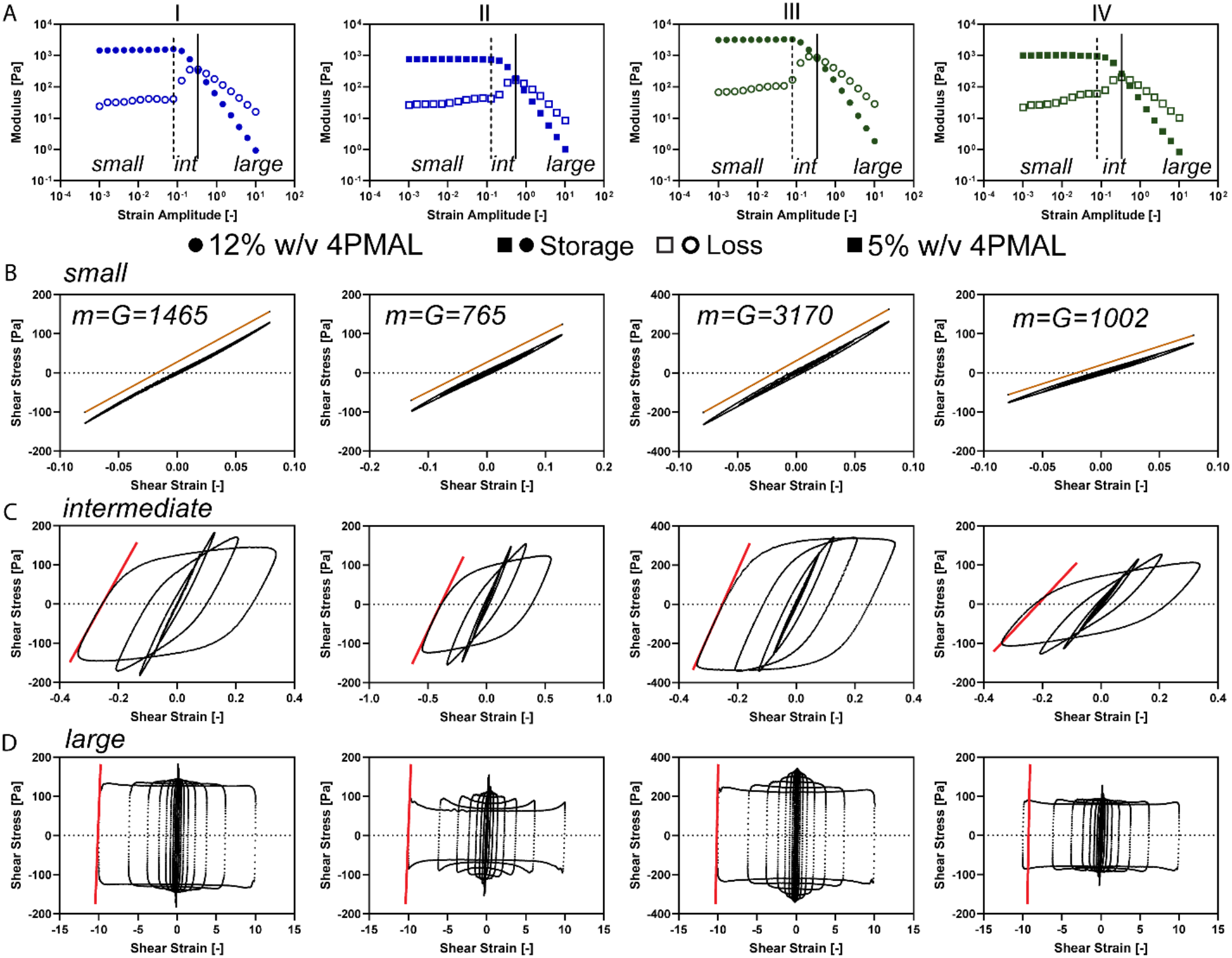
Rheological characterization of the effect of polymer w/v% and average intercrosslink distance on the linear, yielding, and flow behavior of microgel solutions packed at 300 RCF. (A) Amplitude sweeps for 5k PPT (blue, I and II), and 10k PTT (green, III and IV). (B) Transient response of all groups in the linear regime (smaller deformations). (C) Transient response of all groups in the onset of the nonlinear regime (intermediate deformations). (D) Transient response of all groups in the non-linear (larger deformations).

**Table 3.** Summary of KDR model parameter fit from experimental data groups I-IV.

| Group | 4-PMAL (mg/mL) | Crosslinker ID (kDa) | Brittility (Bt) | Elastic modulus (G) | Structural viscosity (η<sub>s</sub>) | Yield stress (σ<sub>y</sub>) | Porosity (%) |
|---|---|---|---|---|---|---|---|
| I | 120 | PTT (5 kDa) | 5 | 1465 | 32 | 130 | 35.3 ± 0.7 |
| II | 50 | PTT (5 kDa) | 3 | 765 | 27 | 110 | 15.0 ± 0.3 |
| III | 120 | PTT (10 kDa) | 5 | 3170 | 66 | 270 | 30.2 ± 2.7 |
| IV | 50 | PTT (10 kDa) | 2.5 | 1002 | 25 | 100 | 27.1 ± 1.9 |

Lissajous curves at smaller strain amplitudes show that the granular hydrogels undergo nearly purely elastic deformations (**Figure 2B**). However, the boundaries at which discrete granular assemblies start to display nonlinear behaviors differ. The onset of non-linearity is affected by the polymer % in the case of the 5K PTT crosslinker (Group I vs II). Here, the transition from linear to non-linear regime occurs at larger strain amplitudes for microgels with lower polymer w/v%. In the case of intermediate (**Figure 2C**) and large deformations (**Figure 2D**), granular assemblies largely exhibit similar yielding and flow behaviors across all tested polymer % and intercrosslink distance variants. The Lissajous curves suggest that materials have constant elastic modulus (red line) even at non-linear regimes (intermediate and larger strain amplitudes).

Considering the effect of PTT crosslinker size on the lower polymer % (groups II vs. IV), amplitude sweeps display similar behaviors. Further, reported compressive moduli (**Figure 1C**) were not statistically significant, suggesting a negligible effect of average intercrosslink on microgel behavior at the lower polymer w/v%.

Lastly, we examined changes in the porosity of the rheological samples by imaging assembled granular hydrogels after centrifugal filtration via confocal microscopy (**Figure S5**). Comparing the porosity of granular hydrogels between groups I and II, and groups III and IV, we observe a reduced porosity with reduced polymer w/v%. We observed a larger reduction for groups crosslinked with smaller (5K) than larger (10K) PTT crosslinkers.

### 3.3 Increasing centrifugal packing increases all model parameters except Brittility

Studies of the effect of intercrosslink distance (Groups V-VII in Table 2) required higher pre-centrifugal packing, moving from 300 to 3000 RCF. As a result, we compared the effect of packing intensity for Group I, which was pre-filtered centrifuged at 300 RCF, with Group V, which used the same microgels but was centrifuged at 3000 RCF (**Table 2**). The same group microgels packed at higher pre-centrifugal speed showed an increase in all model parameters except for Brittillity which showed a 40% reduction in magnitude (Figure S6; Table S1). Not surprisingly, the microgels packed at higher speed (Group V vs Group I) displayed lower levels of porosity, with a and 11% reduction in porosity (Table S1). Interestingly, packing speed did not change the materials’ physical response to deformation in either regime (Figure S6). However, the onset of nonlinear behavior occurs at a lower strain in the higher packing variant (Group V).

### 3.4 Increasing intercrosslink distance reduces all KDR model parameters

After establishing the effect of increased packing, we subsequently compared the effect of crosslinker size in 12% w/v microgels (5K PTT, Group V; DTT, Group VI; 3.5K PDT, Group VII) to define the isolated effects of the average intercrosslink distance on rheological performance (**Table 4**). Amplitude sweeps (**Figure 3A**) show a clear effect on the magnitude of recoverable properties, with a decrease in elastic modulus and structural viscosity with increasing intercrosslink distances (**Table 4**). While yield stress is heavily modulated by the average intercrosslink distance and shows a strong inverse relationship with increasing distance between crosslinks, brittility comparisons between these materials did not display a change with increasing average intercrosslink distance.

**Figure 3:**
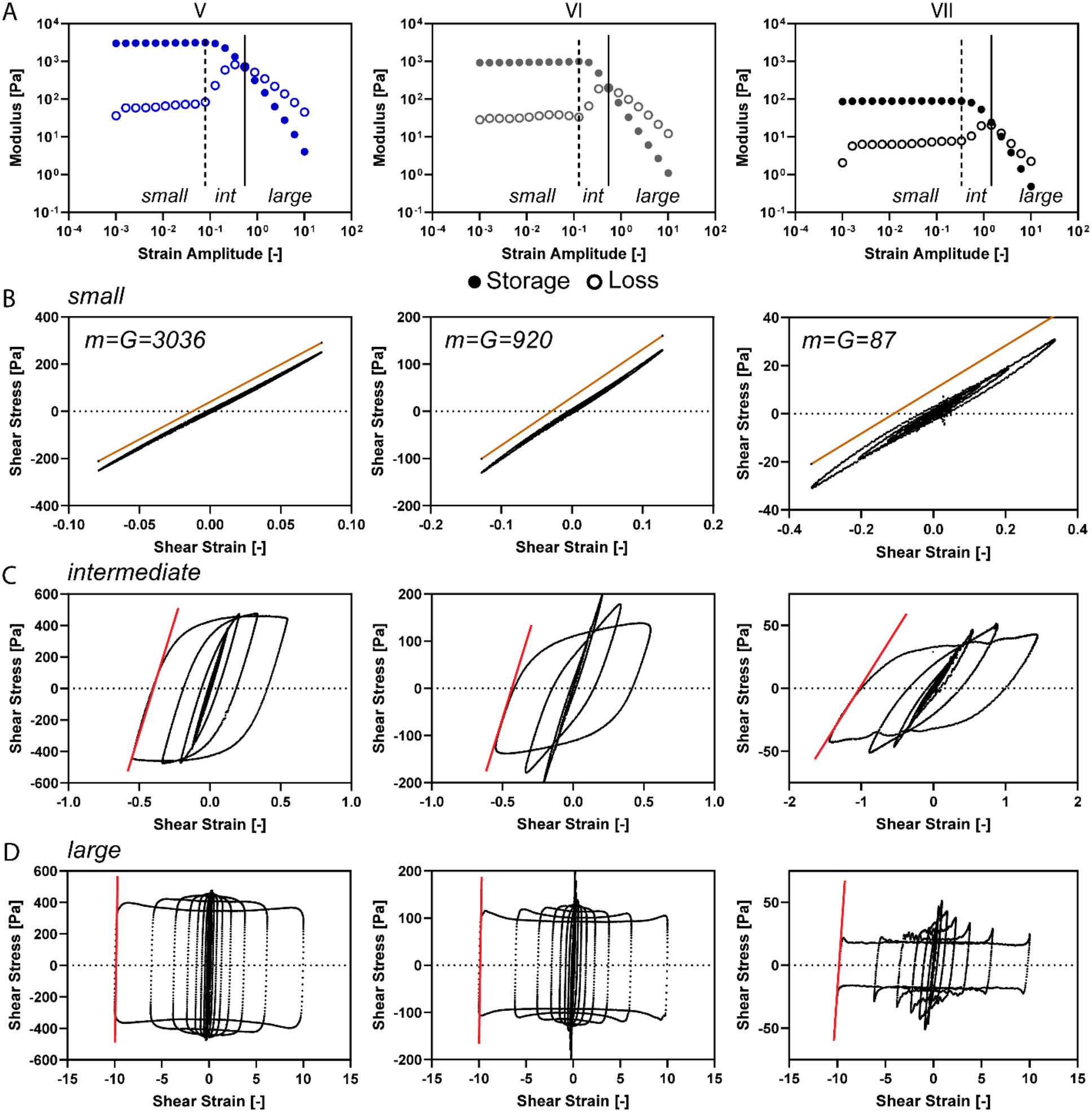
Rheological characterization of the effect of intercrosslink distance on the yielding behavior of microgel solutions packed at 3000 RCF. (A) Amplitude sweeps for 5k PPT (blue, V), DTT (gray, VI) and 3.5k PDT (black, VII). (B) Transient response of all groups in the linear regime (smaller deformations). (C) Transient response of all groups in the onset of nonlinear regime regime (intermediate deformations). (D) Transient response of all groups in the non-linear regime (larger deformations).

**Table 4.**
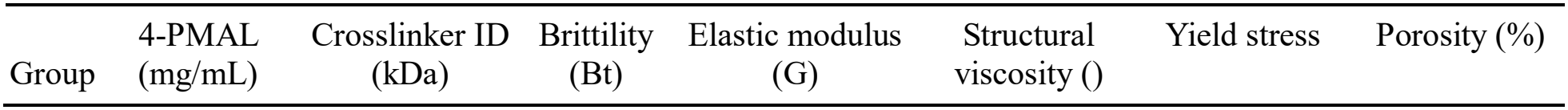
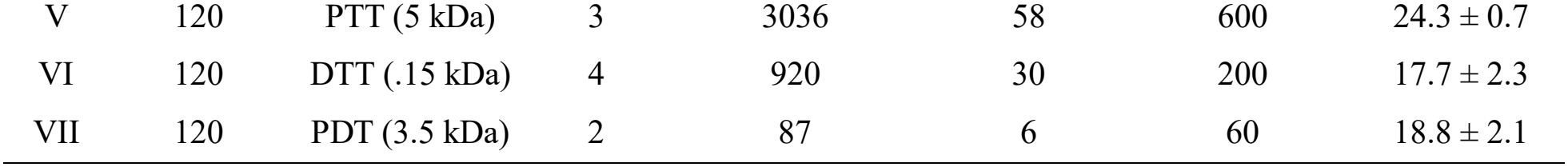
Summary of KDR model parameter fit from experimental data groups V-VII.

| Group | 4-PMAL (mg/mL) | Crosslinker ID (kDa) | Brittility (Bt) | Elastic modulus (G) | Structural viscosity () | Yield stress | Porosity (%) |
|---|---|---|---|---|---|---|---|
| V | 120 | PTT (5 kDa) | 3 | 3036 | 58 | 600 | 24.3 ± 0.7 |
| VI | 120 | DTT (.15 kDa) | 4 | 920 | 30 | 200 | 17.7 ± 2.3 |
| VII | 120 | PDT (3.5 kDa) | 2 | 87 | 6 | 60 | 18.8 ± 2.1 |

The transient response of these materials in the small deformation (linear) regime via analysis of Lissajous curves show they exhibit elastic deformation (**Figure 3B**). However, the microgels with the shortest intercrosslink distance (5K PTT crosslinker; Group V) exhibit nonlinearity at smaller strain amplitudes compared. And as intercrosslink distance increased, the strain at which nonlinearity appeared also increased. Intermediate strain Lissajous curves show that full yielding of the granular assemblies is achieved at higher strains as intercrosslink distance increases (**Figure 3C**).

Not surprising, all these microgel groups (Groups V-VII) packed at higher pre-filter centrifugation displayed a lower porosity (Table 4; Figure S7) when compared to the microgels packed at lower centrifugation speeds (Table 3). Softer microgel variants (Groups Vi and VII) pacjed more than stiffer counterparts, with porosities reducing to 15-18 %, which suggests significant microgel deformation during packing.

### 3.5 Rheological assessment of microgel populations with guest-host interparticle interactions show modest changes in model parameters

We then evaluated the effects of introducing increased adhesion between microgels in granular assemblies. Group I microgels (12% w/v 4PMAL; 5K PTT crosslinker) were functionalized with either a guest (adamantane) or host (β-cyclodextrin) molecule to aid the interparticle adhesion. We performed rheological tests of non-functionalized microgels to microgel assemblies created from 100% guest microgels, 100% host, or a 50:50 a mixture of guest:host microgels. Microgels were pre-filtered centrifuged then filtered centrifuged at 300 RCF. Amplitude sweeps (**Figure 4A**) revealed similar yield stress and structural viscosity (**Table 5**) for all variants along with similar elastic moduli for all groups with the exception of 100% guest microgel group, which had a lower elastic modulus (**Table 5**).

**Figure 4:**
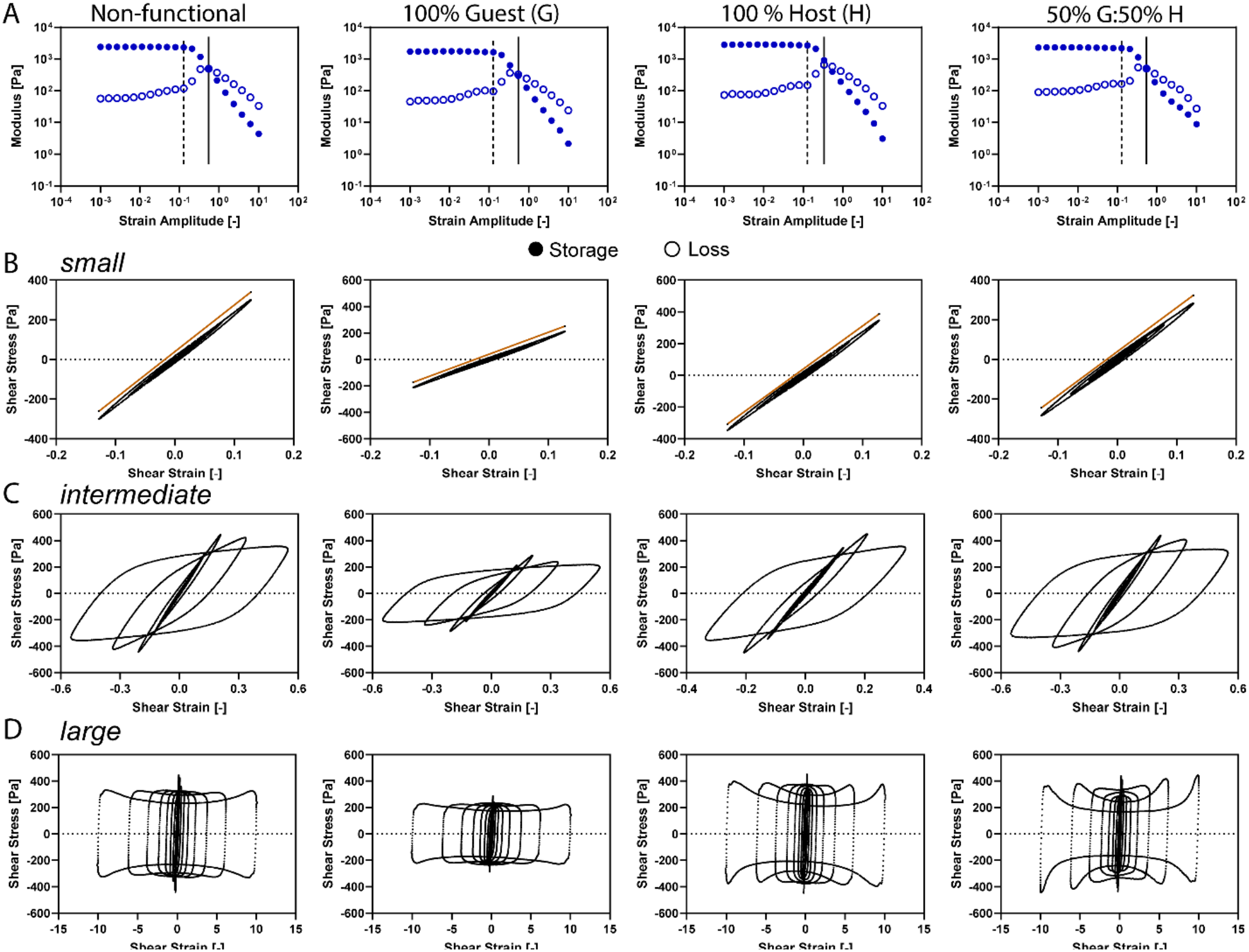
The effect of guest-host particle interactions on the KDR model parameters for group 1 microgels modified with adamantane and cyclodextrin. (A) Amplitude sweeps for non-functional, pure guest microgels, pure host microgels, and 50:50 guest to host mixtures. (B) Transient response of all groups in the linear regime (smaller deformations). (C) Transient response of all groups in the onset of nonlinear regime (intermediate deformations). (D) Transient response of all groups in the nonlinear regime (larger deformations).

**Table 5.** Summary of KDR model parameter fit from experimental data group I after guest-host modification.

| Group | 4-PMAL (mg/mL) | Crosslinker ID (kDa) | Brittility (Bt) | Storage (G) | Structural viscosity (Pa s) | Yield stress (kPa) |
|---|---|---|---|---|---|---|
| Nonfunctional | 120 | PTT (5 kDa) | 10 | 2408 | 56 | 300 |
| 100% G | 120 | PTT (5 kDa) | 5 | 1718 | 49 | 250 |
| 100% H | 120 | PTT (5 kDa) | 7 | 2812 | 78 | 370 |
| 50:50% G:H | 120 | PTT (5 kDa) | 10 | 2304 | 89 | 300 |

Plotting transient rheology via Lissajous curves in the linear regime (**Figure 4B**), onset of nonlinear regime (**Figure 4C**), and nonlinear regime (**Figure 4D**), revealed that all groups, regardless of guest-host interactions) share similar linear to nonlinear transitions with an onset of nonlinearity at similar strain amplitudes. Comparing non-functionalized microgels to 50:50 guest:host microgels, the inclusion of guest-host interactions did not alter the elastic modulus, an observation made also by others in adamantane:cyclodextrin modified PEG microgels.(*3, 31*) Also consistent with adamantane:cyclodextrin modified PEG microgels,(*31*) the yield stress was not strongly influence by huest-host interparticle interactions. In this work, Brittility was not strongly influenced by guest:host interparticle interactions (non-functionalized vs. 50:50 guest:host microgels). The structural viscosity was strongly influenced by guest:host interactions, with a 45% increase in structural viscosity for granular assemblies containing 50:50 guest:host microgels. The transient behavior in the nonlinear regime captured by the Lissajous curves in **Figure 4D**, demonstrate complex flow behaviors captured by brittility. However, the transient data suggests that much of the guest-host rheology is being dictated by the host molecule.

## 4 Discussion

Polymeric microgels are becoming increasingly ubiquitous in modern tissue engineering and drug delivery.(*8, 32, 33*) While often used due to their injectable nature,(*17*) they are also increasingly being used as carriers of cargo (e.g., cells, biomolecules).(*34, 35*) This requires more specific interrogation of the network architecture that defines the hydrogel microgels. Microgels are also increasingly deployed as bioinks in additive manufacturing applications,(*36*) necessitating improved insight regarding their yielding behavior. We recently reported that the KDR model can accurately capture the yielding response of granular hydrogels, showing gelatin and PEG microgels exhibit distinct yielding behaviors.(*7*) Not surprisingly, polymer % and microgel size dispersity most significantly impacted the yielding of PEG microgels. This important first step established a continuous approach to consider yielding and flow of granular assemblies. It also identified Brittility, calculated as local vs. global modulus, as a critical parameter for considering the rheological performance of granular hydrogels. In this current work, we expand upon this observation and define the relationship between molecular scale parameters on the rheological performance of a model PEG microgel system. Notably, granular assembly yielding behavior can be modulated via polymer w/v%, the average intercrosslink distance of the polymer network itself, and the inclusion of interparticle guest-host interactions (stickiness). Importantly, the KDR model provides a framework to connect molecular scale (polymer density, intercrosslink distance) and processing (microgel packing, interparticle adhesion) with macroscale yielding performance.

Microgel polymer % impacts recoverable parameters such as elastic modulus and structural viscosity in a directly proportional manner. In both tested crosslinkers (5k and 10k PTT), reducing macromer % reduced elastic modulus, structural viscosity, yield stress, and brittility. Interestingly the effect of polymer % was also shaped by intercrosslink distance. Specifically, increasing intercrosslink distance and reducing polymer % most significantly reduced elastic modulus, structural viscosity, yield stress, and brittility. At the lower polymer w/v%, increasing intercrosslink distance did not alter the model parameters. This analysis also brings forth an interesting finding as the amplitude sweeps of Groups II vs. IV (increasing intercrosslink distance at low polymer w/v%); their nonlinear behavior as well as model parameters are nearly identical. However, the onset of yielding in the linear regime has occurred earlier for larger intercrosslink distance (group IV). The quicker onset of yielding suggests larger intercrosslink variants achieve flow at smaller deformations compared to shorter intercrosslink variants – a critical insight regarding processing and printing of these materials. This suggests is possible to create granular inks with very similar compositional properties, but different handling and processing requirements (i.e. pipetting, injecting, printing) via intercrosslink distance tuning.

Granular particle fraction (porosity) and particle shape have been identified as biological design parameters,(*8, 14*) motivating our consideration of porosity. Granular assembly porosity reduced as polymer % was reduced, likely due to the resultant change in microgel stiffness. We hypothesize that stiffer microgels are less prone to deformation when packed compared to softer microgels. Ranking microgel groups based on stiffness (Groups I, III, IV, and II; stiffer to softer), we note that softer microgels pack at higher degree and exhibit lower porosity. Microgel stiffness also explains as to why there is a larger drop in porosity from groups I to II compared to III to IV. Microgel packing and resultant rheological parameters were also strongly influenced by processing conditions. Comparing Groups I and V (same microgels, increased packing speed), we observe a drop in porosity at the higher packing speeds. Increasing packing speed greatly influenced the magnitude of the model parameters, with all except Brittility exhibiting an increase with increasing packing speed. With Brittility defined as the ratio of local:bulk elasticity, this is not surprising as increasing packing speed effectively increased bulk elasticity of the system while the local microgel properties remained the same.

Analysis of the isolated effects of microgel intercrosslink distance were consistent with classical behavior of elastic materials(*37–39*) where larger intercrosslink distances (e.g., greater swelling) reduce elasticity. For PEG microgels, increasing intercrosslink distance reduced granular assembly elastic modulus, structural viscosity, and yield stress. These PEG microgels with increasing intercrosslink distance show similar elastic behavior (small deformation response), but distinct yielding (intermediate deformation response) and flow (large deformation response) behavior. This response demonstrates that the underlying molecular parameters of the network within discrete microgels can be leveraged to control granular material response to a range of deformation conditions without having to change the material’s chemical identity. For example, granular assemblies can exhibit similar physics in the elastic regime (albeit at different magnitudes) but can initiate yielding at different rates. And further, they can be tuned to flow and unyield distinctly from one another by increasing or reducing the intermediate deformation regime. Porosity estimations in these rheology groups (V-VII) show lower porosity values compared to the lesser packed groups (I-IV), as expected due to the higher centrifugation. However, group V which is the stiffest of the highly packed group, has higher porosity than that of groups VI and VII, likely the stiffness of these particles is resisting further deformation of the microgels.

Finally, we extended the use of the KDR framework to consider adhesive interactions between microgels. Functionalization of microgel surface to alter interparticle stickiness is increasingly common approach.(*10, 31*) While many of these changes have been introduced to regulate injectability or improve resolution of printed granular geometries, the use of charged macromolecules (e.g., glycosaminoglycans) in microgel design can modulate interparticle adhesion. In this work we functionalized PEG microgels with a consistent polymer network with either adamantane (guest) or cyclodextrin (host) molecules. We did not observe changes in model parameters brittility, yield stress, or storage modulus (**Table 5**) between non-functionalized and 50:50 guest:host microgels assemblies. This effect was not surprising given these microgel variants both contained the same polymer network. However, the inclusion of guest or host molecules as pendant groups that can interact with each other changed the structural viscosity, which almost doubles when interparticle interactions are present. The structural viscosity is conceptualized as the resistance of the network to deformations. So, while in the linear (small deformations) and yielding (intermediate deformations) regimes all groups (pure counterparts vs guest-host mixtures) behave similarly, their flow behavior (large deformations) is distinct. The unyielding behavior of non-functionalized microgels compared to guest:host functionalized microgel mixtures show that granular assemblies containing guest;host interactions undergo a form of restructuring that is more abrupt than non-functionalized microgels. We attribute this abrupt unyielding in guest:host microgels to increased “stickiness” due to the guest:host interactions that is captured by the increased structural viscosity, although this would warrant further studies using confocal rheology.(*40*) It is worth noting that while our observation of no significant changes in conventional rheology metrics for non-functionalized vs. guest:host microgels is consistent with prior studies,(*3, 31*) the functional aspects of a guest:host functionalization has been shown to aid in the shape retention of printed or molded guest:host functionalized hydrogels.(*3*)

The results in this study highlight while conventional microgel parameters (particle size, packing) influence the rheology of granular hydrogels, the underlying polymer network provides an exciting avenue for additional complexity in rheological behavior for small, intermediate, and large deformation regimes. And further, the KDR model provides a single framework to report complex rheological phenomena of granular materials able to resolve effects from molecular architecture to macroscale packing and interparticle adhesion. As the complexity and heterogeneity of granular hydrogel designs increase, it is not sufficient to report an amplitude sweep. Transient behavior should be captured as it informs materials performance for a wide range of applications, including 3D printing as well as injectables for tissue engineering and drug delivery.(*35, 41, 42*) This is especially important in applications in which the granular hydrogel is being used as an injectable delivery vehicle in which biomolecule elution rates are strongly governed by the underlying polymer network. Despite their importance, characterization of how molecular changes affect the yielding and flow behavior of granular hydrogels had not been readily studied until now. Insights from this work are of equal importance given the increasing use of cell-laden microgels for delivery (*43, 44*), 3D tissue printing (*45*), and to create engineered tissue models(*46, 47*). The KDR model provides a single framework to connect underlying polymer network molecular parameters with model parameters that represent the elastic (linear, recoverable), transient (yielding), and flow (non-linear, unrecoverable) behavior of granular materials. This work provides a foundation for using rheology to inform the design of granular hydrogels instead of considering rheological performance as an outcome of granular hydrogel design parameters. It also provides a framework to monitor time-dependent changes to the underlying network parameters of granular tissue models in response to dynamic processes of remodeling or in the context of changes with disease or aging where the molecular parameters of the network evolve.

## Conflict of Interest

The authors declare that they have no competing interests.

## Contributions (CRediT statement)

V.R.L. and J.L contributed equally to this work and are co-first authors. V.R.L.: Conceptualization, data curation, formal analysis, visualization, investigation, methodology, writing – original draft, writing – review & editing. J.L.: Conceptualization, data curation, formal analysis, investigation, methodology, writing – original draft, writing – review & editing. J.B.: formal analysis, investigation, methodology. S.A.R: Conceptualization, resources, funding acquisition, supervision, writing – review & editing. B.A.C.H.: Conceptualization, resources, project administration, funding acquisition, supervision, writing – review & editing.

## Data availability statement

All the data needed to evaluate the conclusions in the paper are present in the paper and the Supplementary Materials.

## Acknowledgements

This work was funded by the National Institute of Diabetes and Digestive and Kidney Diseases of the National Institutes of Health, Award Number 2 R01 DK099528. Imaging analyses were performed using the Multimodal Biomedical Imaging Shared Resources within the Cancer Center at Illinois (CCIL), which is partially supported by the NCI Cancer Center Support Grant (CCSG) award number P30 CA275774. This manuscript is the result of funding in whole or in part by the National Institutes of Health (NIH). It is subject to the NIH Public Access Policy. Through acceptance of this federal funding, NIH has been given a right to make this manuscript publicly available in PubMed Central upon the Official Date of Publication, as defined by NIH. The content is solely the responsibility of the authors and does not necessarily represent the official views of the NIH. The authors are also grateful for further funding provided by the Department of Chemical and Biomolecular Engineering and the Carl R. Woese Institute for Genomic Biology at the University of Illinois Urbana-Champaign.

## Notes

### Competing Interest Statement

The authors have declared no competing interest.

