## Supplemental Information for "Microgel network structure, stiffness, and interparticle interactions shape multiscale rheological properties of granular hydrogels"

600 S. Mathews Ave.

Urbana, IL 61801

Phone: (217) 244-7112

Fax: (217) 333-5052

e-mail: [bharley@illinois.edu](mailto:bharley@illinois.edu)

**Keywords:** granular hydrogel; rheology; hydrogel network architecture; yield-stress material

### 1 Supporting information

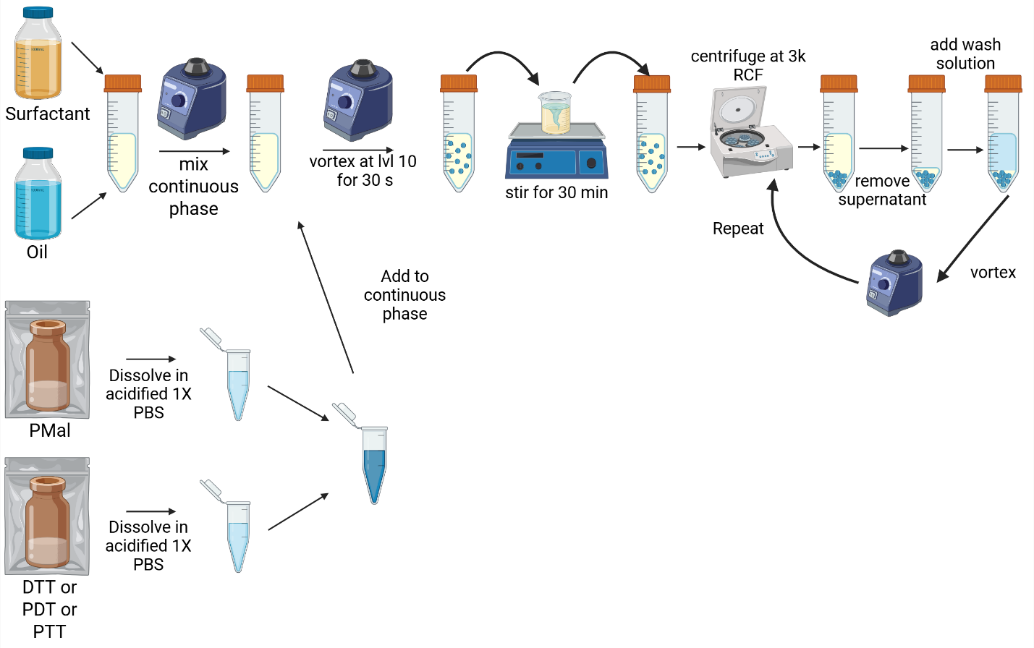

**Figure S1**. Schematic representation of microgel formation procedure via batch emulsions.

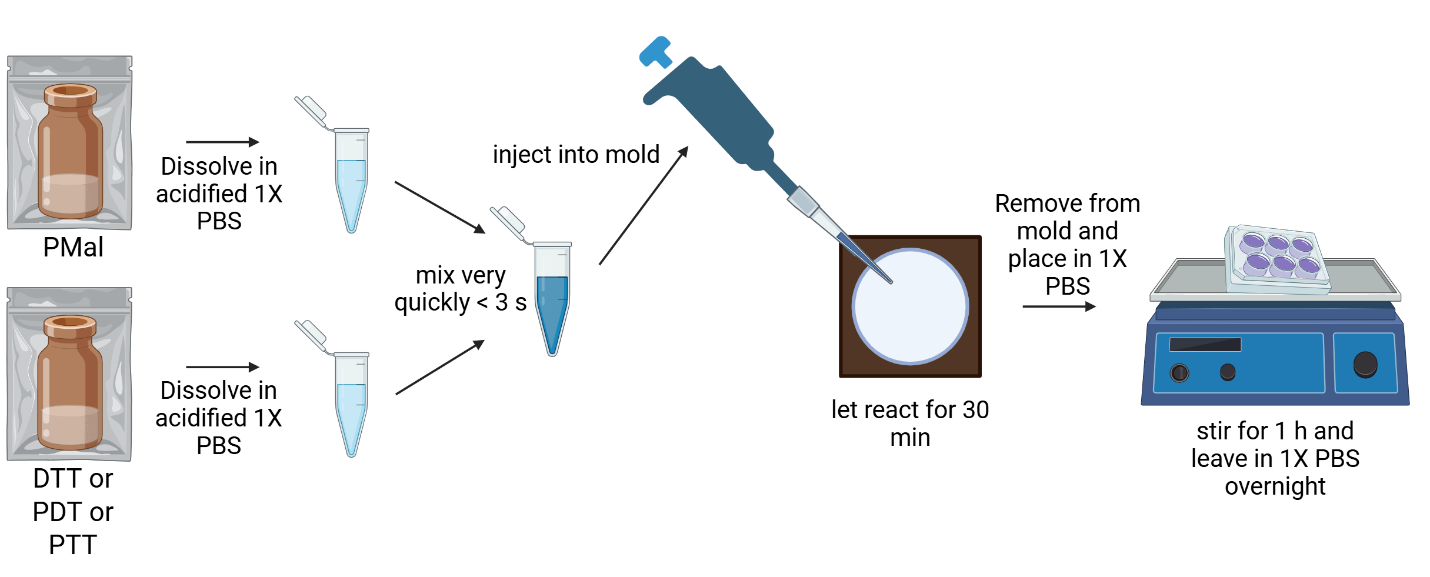

**Figure S2**. Macrogel formation for compressive assessment of the polymer network structure effects on stiffness. Created with Biorender.

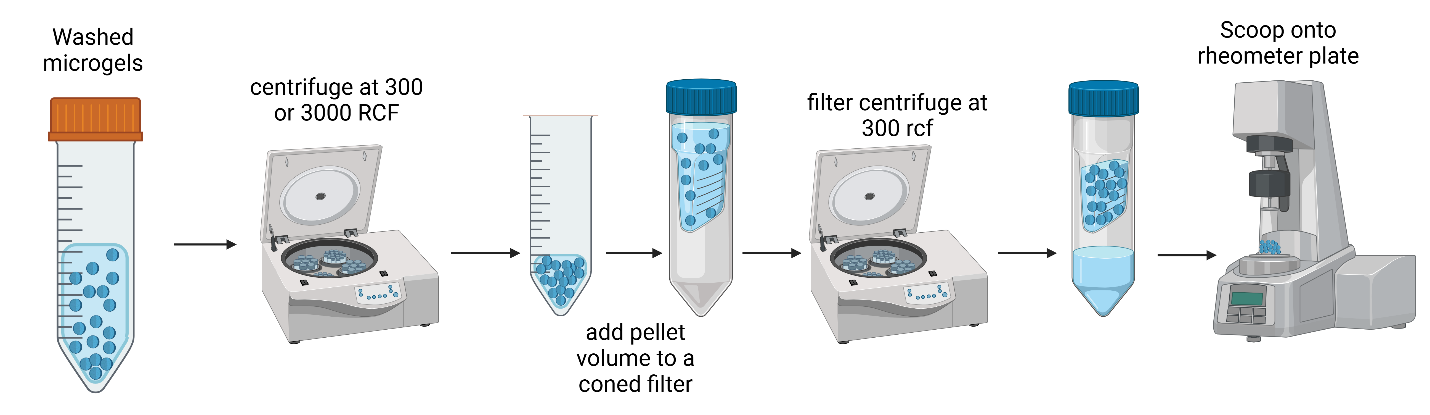

**Figure S3**. Granular hydrogel formation for rheological assessment. Created with Biorender.

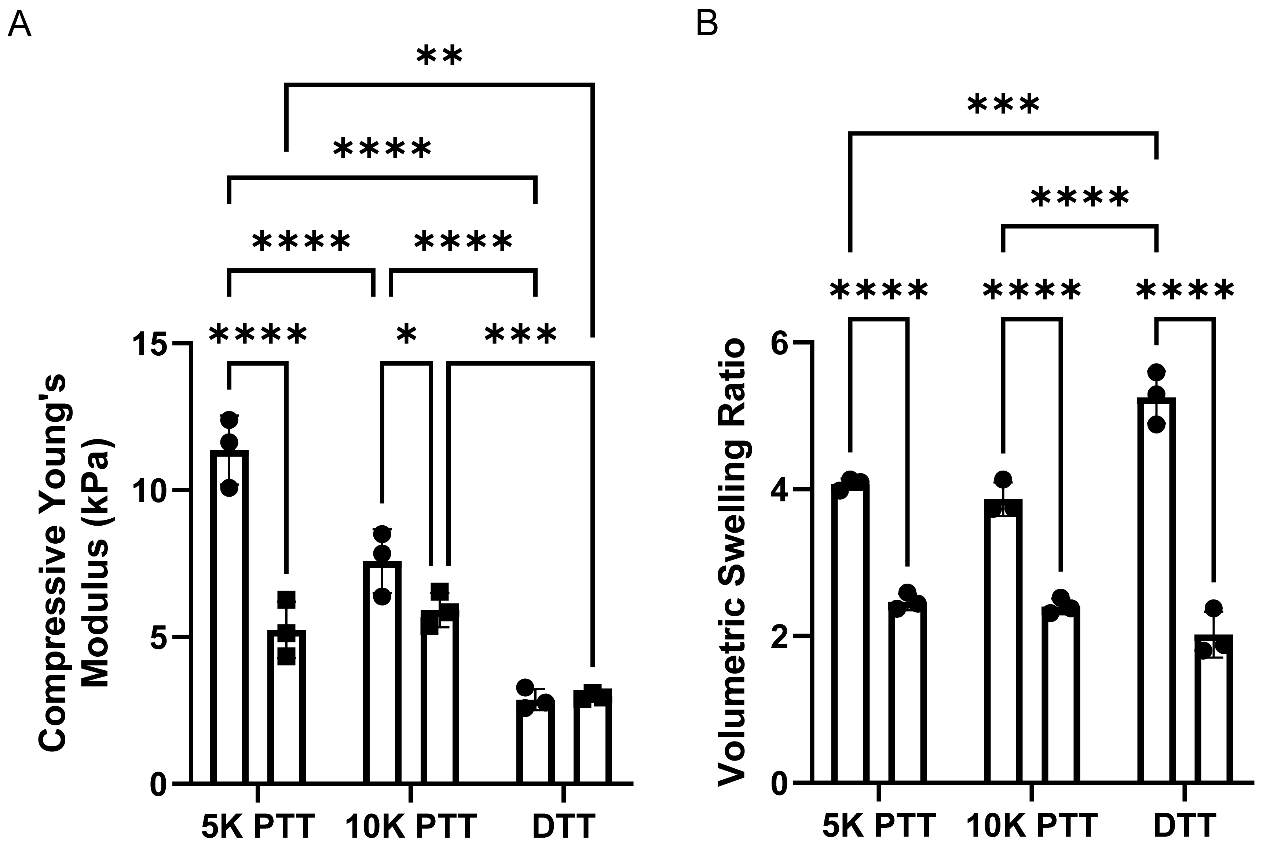

**Figure S4.** Two-way ANOVA of (A) compressive Young’s modulus and (B) volumetric swelling of hydrogels in groups 1-6.

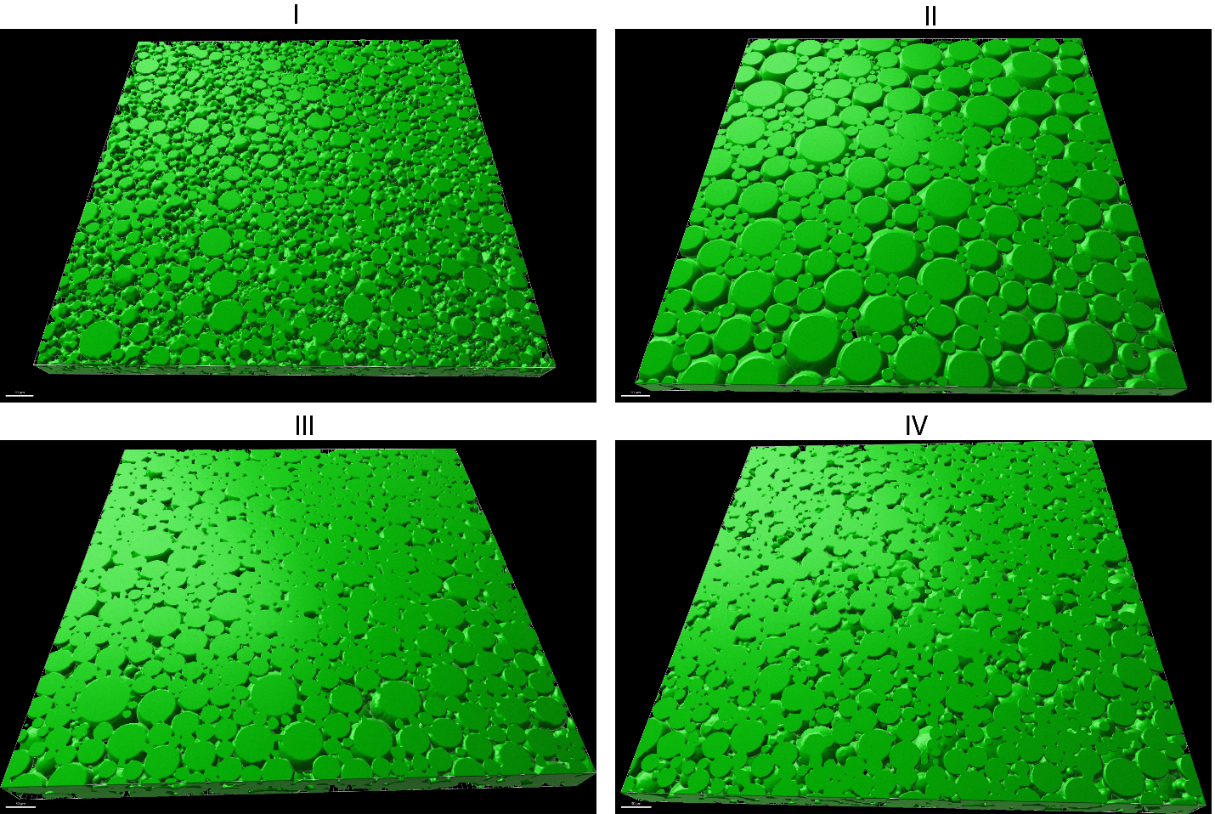

**Figure S5. 3D reconstructions of packed microgel pellets for groups I-IV.**

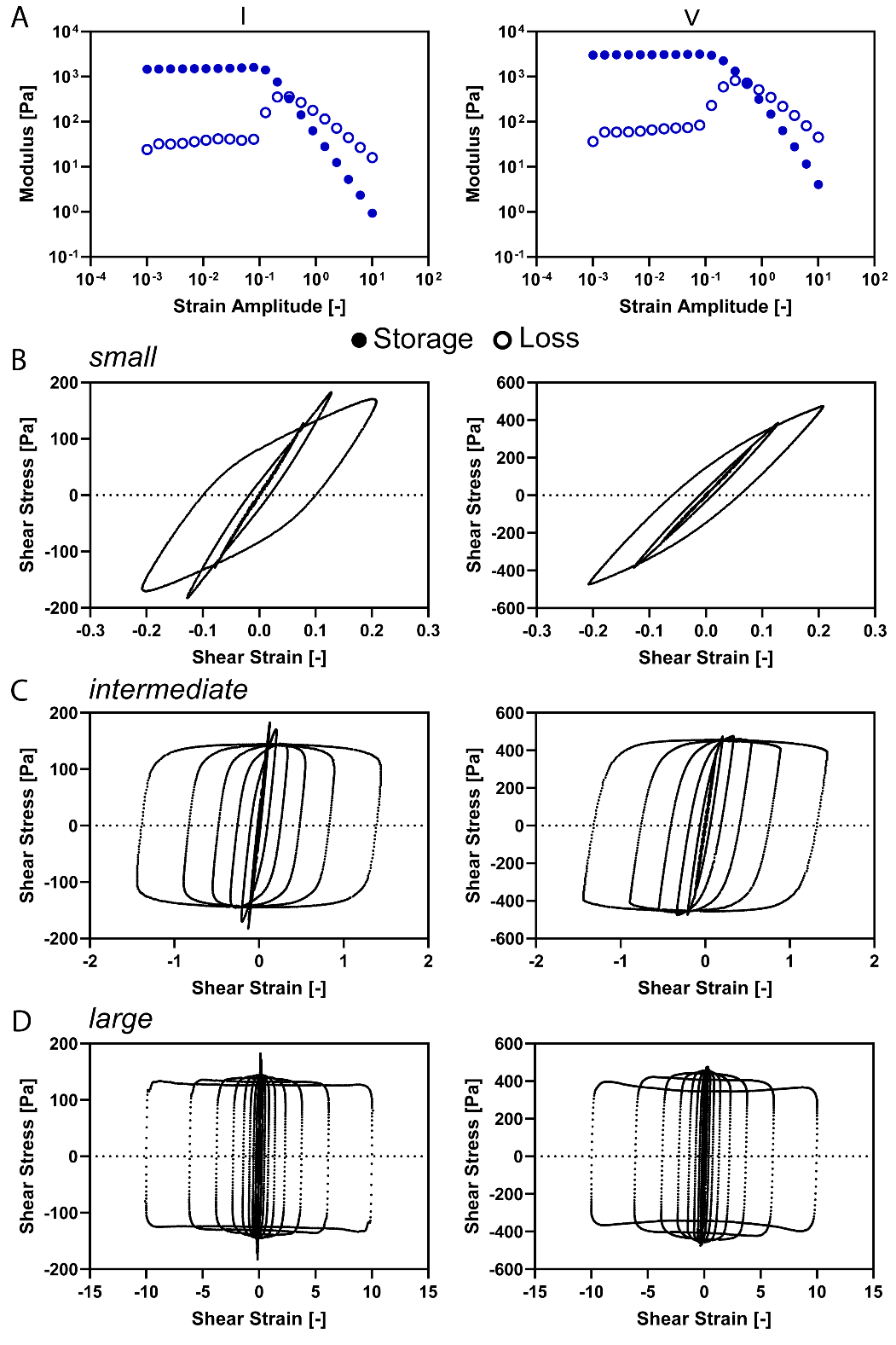

**Figure S6. Rheology groups I and V comparison.**

**Table S1**: Summary of KDR model parameter fit from experimental groups I and V to compare higher packing effects.

| Group | 4-PMAL (mg/mL) | Crosslinker ID (kDa) | Brittility (Bt) | Storage (G’) | Structural viscosity () | Yield stress | Porosity (%) |
| --- | --- | --- | --- | --- | --- | --- | --- |
| I | 120 | PTT (5 kDa) | 5 | 1465 | 32 | 130 | 35.3 ± 0.7 |
| V | 120 | PTT (5 kDa) | 3 | 3036 | 58 | 600 | 24.3 ± 0.7 |

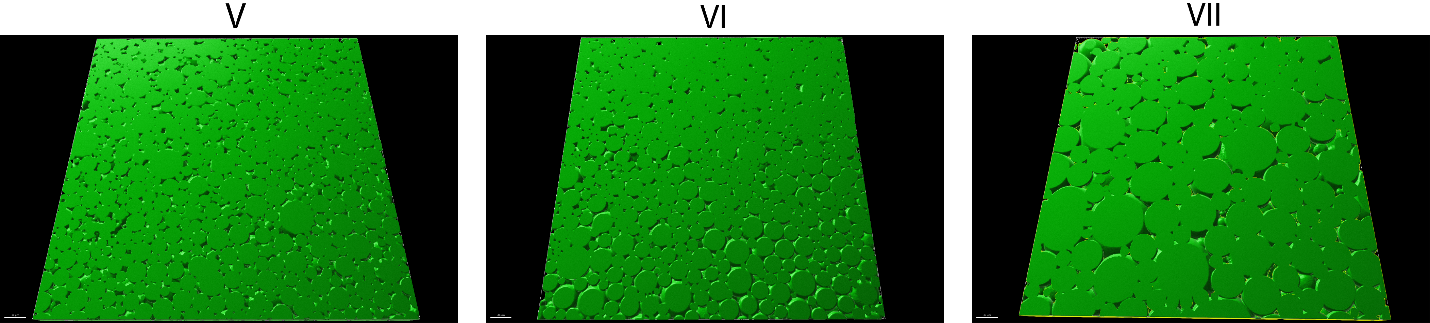

**Figure S7. 3D reconstructions of packed microgel pellets for groups V-VII.**
